# SOAPnuke3: fast and memory-efficient FASTQ preprocessing

**DOI:** 10.64898/2026.12.01.770427

**Authors:** Yuxin Chen, Chun Gong, Shengkang Li, Xin Li, Yuxiang Li, Yong Zhang

## Abstract

**Background:** FASTQ quality control is an early step in workflows for human variant calling, RNA-seq quantification and metagenomic pathogen surveillance. In nf-core/sarek, users can trim adapters before read alignment [1]. RASflow uses a quality report to guide the decision to trim before quantifying gene expression [2], while PathoGFAIR uses fastp v0.23.2 to assess and filter reads before pathogen identification [3]. These choices determine which reads, and which bases within them, enter the downstream analysis.

The cost of preprocessing accumulates across samples. In 2025, UK Biobank reported whole-genome sequencing (WGS) data for 490,640 participants at an average depth of 32.5× [4]. At this scale, even a modest reduction in the time needed to filter one sample can save substantial computing time across a cohort. When memory limits the number of jobs a cluster node can accommodate, a smaller memory footprint can also allow more samples to run concurrently. On rented infrastructure, it can make a less expensive instance suitable for the same job.

Established tools such as SOAPnuke [5], fastp, Trimmomatic and Cutadapt already support common trimming and filtering operations (Additional file 1). Here we present SOAPnuke v3, a re-engineered version for fast, low-memory FASTQ preprocessing. SOAPnuke v3 supports configurable workflows for single-end and paired-end reads. On the complete HG002 whole-genome dataset, v3 had a shorter median runtime and lower median peak resident set size (RSS) than the tested SOAPnuke v2 and fastp profiles at 8, 16 and 32 threads. The three profiles yielded similar single-nucleotide polymorphism (SNP) and indel F1 scores in downstream variant calling.

## Discussion

### Performance on a complete human genome

We used the complete HG002 run SRR37356337 [6] as input data for benchmarking SOAPnuke v3.0.0 against SOAPnuke v1.6.5, SOAPnuke v2.1.10, fastp 1.4.0, Trimmomatic 0.41, and Cutadapt 5.2 (Table S2). This dataset totals 129.1 Gbp, corresponding to approximately 41.6× nominal depth. Each tool processed the same compressed paired-end FASTQs as an ordinary human WGS preprocessing task.

All tools used a minimum read length of 30 bp. SOAPnuke and fastp performed whole-read filtering by quality without base-level quality trimming. SOAPnuke v1/v2 defined Q ≤ 5 as low quality and discarded reads with ≥50% low-quality bases or ≥5% Ns. Under the same low-quality definition, SOAPnuke v3 applied stricter cutoffs: reads with >50% low-quality bases or >5% N bases were rejected, and both mates of a pair were required to pass filtering. fastp used the same quality definition and >50% rejection threshold, with a maximum of seven Ns and poly-G trimming disabled. Trimmomatic and Cutadapt performed Q20 end trimming. After trimming, Trimmomatic allowed up to seven Ns, while Cutadapt limited Ns to 5% of a read. Adapter trimming, overlap correction and merging were disabled for all tools supporting these features. Table S3 provides the complete commands and compression settings.

The benchmark record [7] contains three preprocessing observations per tool at each of 8, 16 and 32 threads. Runs used the same shared dual-socket Intel Xeon Gold 6442Y host with Lustre storage. Figure 1 and Table S4 show medians and individual observations.

**Figure 1.**
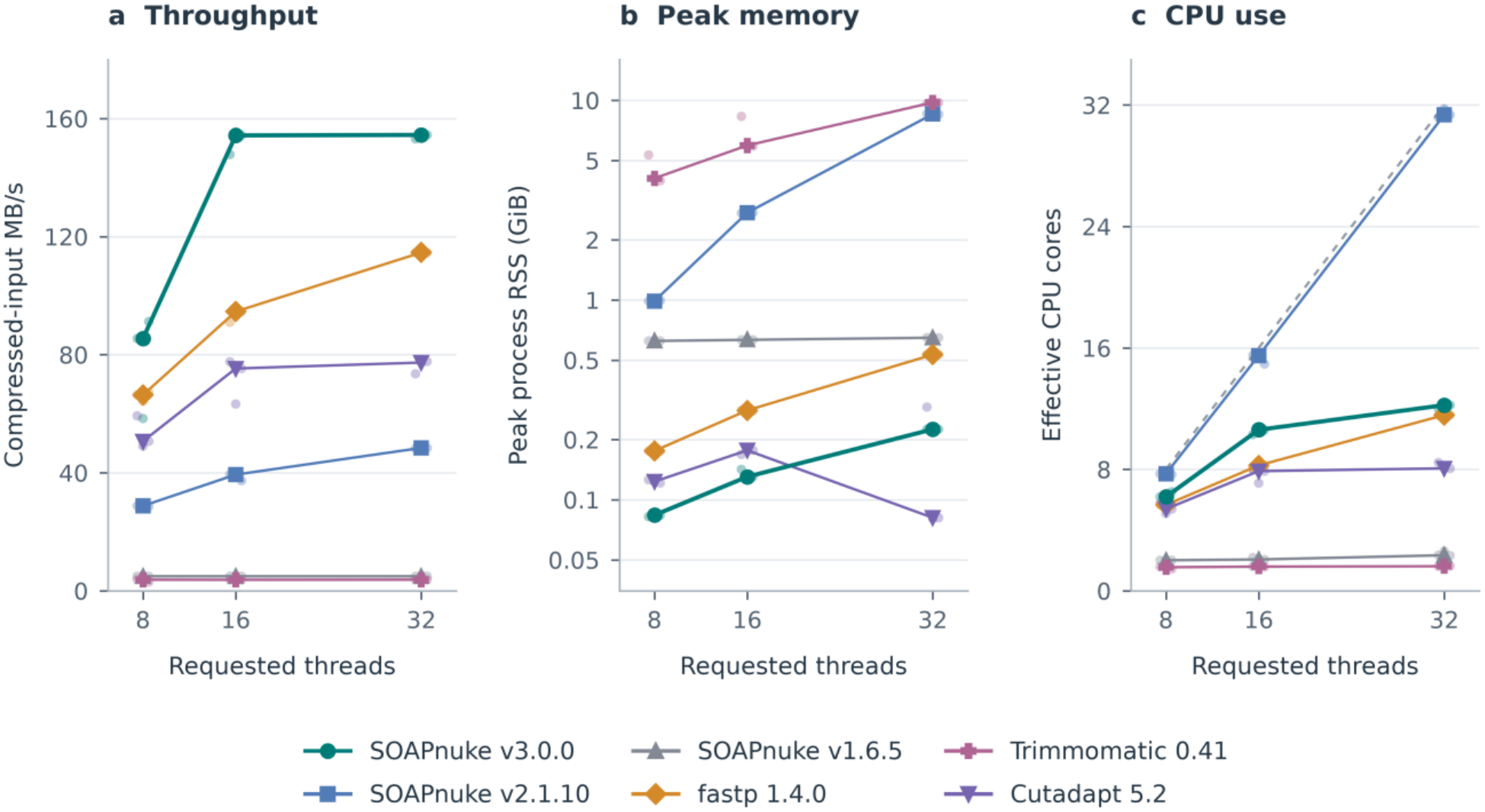
Preprocessing performance across thread settings. (a) Compressed input throughput in MB/s. (b) Peak RSS on a log scale. (c) Effective CPU cores, calculated as as total process CPU utilization percentage divided by 100. Lines show medians of three runs. Light points show individual runs, with horizontal jitter for visibility. The dashed line in (c) denotes the requested thread count. All tests used the same 129.1-Gbp HG002 input on a shared node. Peak RSS does not measure total memory across the process tree. Filtering profiles and output compression settings differed (Table S3).

SOAPnuke v3 achieved the shortest median runtime of all six tools at every thread count. At 8, 16 and 32 threads, its median runtime was 11.3, 6.3 and 6.3 minutes, respectively, versus 33.7, 24.6 and 20.0 minutes for SOAPnuke v2.1.10, corresponding to 3.0×, 3.9× and 3.2× speedups. Relative to fastp at the same requested thread counts, SOAPnuke v3 cut preprocessing time by 22%, 39% and 26%. Its combined compressed-input throughput rose from 85.4 MB/s at 8 threads to roughly 154 MB/s at 16 and 32 threads (Figure 1a).

Across the three thread configurations, v3’s median peak RSS was 0.084, 0.130 and 0.225 GiB, 52– 58% below fastp and 92–97% below v2.1.10 (Figure 1b). Cutadapt had the lowest RSS at 32 threads, although this process-level measure may omit child-process memory. With 16 threads, v3 nearly matched its shortest observed median runtime while using less memory than at 32 threads. Increasing threads from 16 to 32 lifted median effective CPU utilization from 10.6 to 12.2 cores with almost no runtime reduction (Figure 1c). Extra threads brought little performance return for this workload. These data support resource-sizing decisions; cloud billing and concurrent-workload throughput were not assessed.

### Downstream variant calling

Downstream variant calling was performed once per preprocessing profile, using retained paired-end reads from the 32-thread run. Reads were aligned to the GRCh38 reference assembly with hs38d1 decoys using BWA-MEM2, followed by duplicate marking, base quality recalibration, and variant calling with GATK 4.6.2.0. Hard-filtered variant calls were evaluated with hap.py/RTG vcfeval against the Genome in a Bottle (GIAB) HG002 v4.2.1 truth set within autosomal confident regions [8]. Supplementary Methods and Tables S2, S5 and S6 provide run parameters, input dataset identities and raw accuracy counts.

Reads processed with SOAPnuke v3 yielded F1 scores of 98.86% for SNPs and 99.24% for indels, similar to those of other tools (Table 1). SOAPnuke v1 and v2 retained the same paired-read content in different FASTQ orders. They were analyzed separately and yielded different alignments and variant calls.

**Table 1.** Downstream variant-calling accuracy across preprocessing profiles. Precision, recall and F1 are percentages relative to the GIAB HG002 truth set. For SOAPnuke v3.0.0 and fastp 1.4.0, results were carried forward after both cleaned FASTQ files from each tool matched its own previously analyzed inputs byte for byte (Supplementary Methods, Section 4). These single-sample results are descriptive. Table S6 gives the underlying counts.

| **Preprocessing tool** | **SNP precision** | **SNP recall** | **SNP F1** | **Indel precision** | **Indel recall** | **Indel F1** |
|---|---|---|---|---|---|---|
| SOAPnuke v3.0.0 | 99.6876 | 98.0504 | 98.8622 | 99.4573 | 99.0279 | 99.2422 |
| SOAPnuke v2.1.10 | 99.6875 | 98.0505 | 98.8622 | 99.4568 | 99.0277 | 99.2418 |
| SOAPnuke v1.6.5 | 99.6883 | 98.0510 | 98.8629 | 99.4559 | 99.0273 | 99.2411 |
| fastp 1.4.0 | 99.6880 | 98.0505 | 98.8625 | 99.4562 | 99.0277 | 99.2415 |
| Trimmomatic 0.41 | 99.6879 | 98.0485 | 98.8614 | 99.4559 | 99.0300 | 99.2425 |
| Cutadapt 5.2 | 99.6849 | 98.0568 | 98.8641 | 99.4418 | 99.0469 | 99.2440 |

For this paired-end WGS dataset, SOAPnuke v3 ran faster and showed a lower peak per-process RSS than SOAPnuke v2 and fastp across all tested thread settings, with no meaningful degradation in downstream F1 of SNP and indel. Its performance across other library types, datasets and preprocessing workflows remain to be assessed.

## Methods

### Software design and implemented functions

SOAPnuke v3 is a modular FASTQ preprocessing suite implemented in Rust, with hand-integrated native compression libraries to reduce dependency overhead. The core `process` subcommand carries out trimming, filtering and quality control (QC); four additional subcommands deliver auxiliary configurable functions.

The ‘process’ subcommand (Figure 2a) accepts single-end, separate-mate, interleaved and lane-split FASTQ files as input. Before any trimming operation begins, users may lock in selected read intervals and capture UMI or barcode labels from raw sequences. This tagging step is purely an extraction pass and does not carry out sample demultiplexing, which is handled separately. Trimming rules cover adapter sequences, low-quality terminal segments and repetitive homopolymer tails, all configurable by the user. Adapter detection relies on overlap alignment with controlled substitution tolerance and can infer candidate adapter sequences directly from the input dataset. Where paired mates overlap, the pipeline can either correct discrepant bases using available quality scores or merge compatible pairs into a single consensus read. Filters act on four independent attributes: read length, per-base quality, N-base fraction and local sequence complexity. A separate, optional k-mer screening step against a reference allows matching reads to be flagged for logging, retained or discarded. By default, a read pair is preserved only after both mates pass all active filtering criteria. Output options include paired FASTQ records, optional singleton reads and merged consensus sequences, alongside built-in subsampling and file splitting. QC metrics can be exported as JSON or rendered into an HTML report. An optional read repetition summary reports repeated sequences in an input prefix.

**Figure 2.**
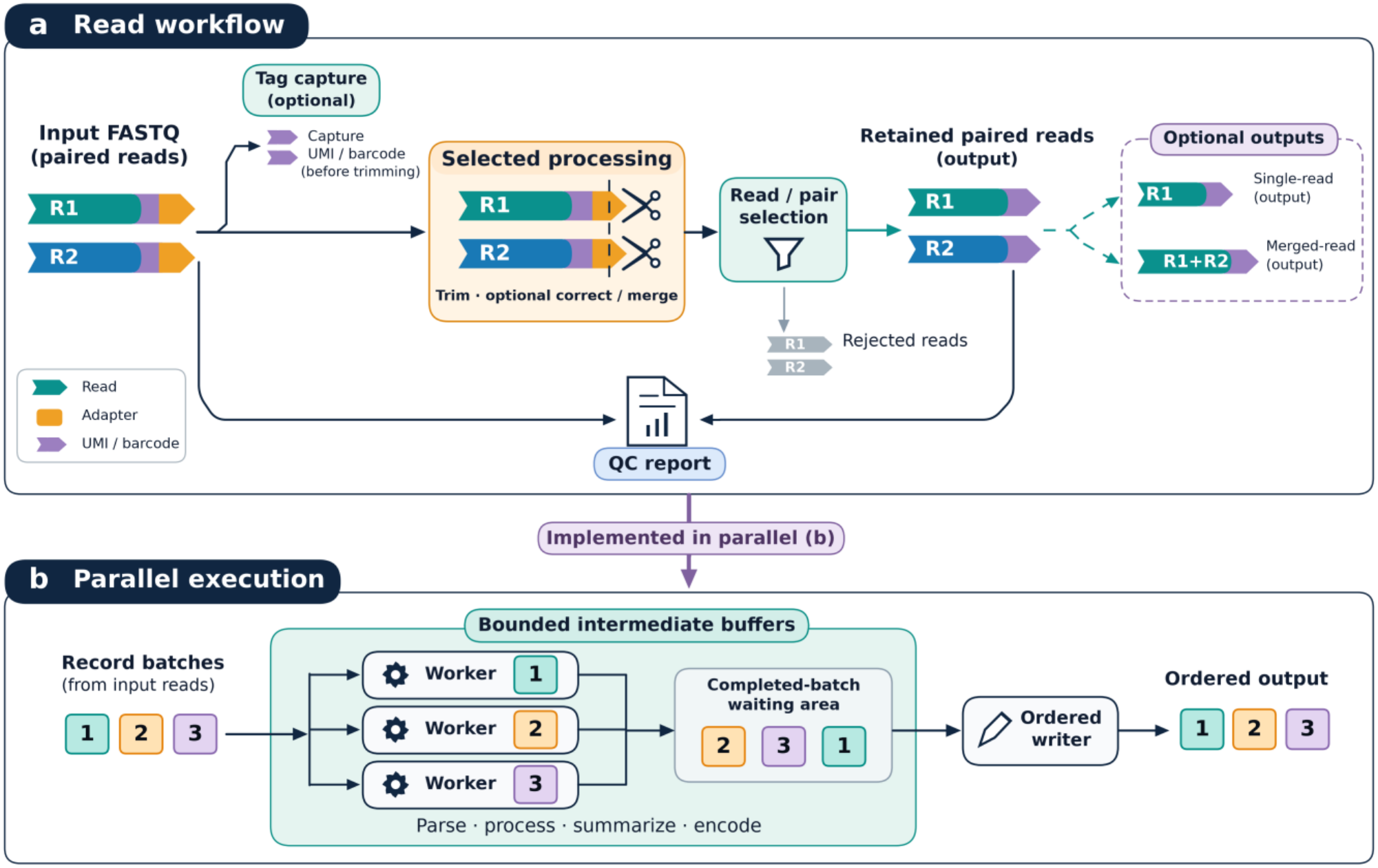
Multi-threaded workflow within the process subcommand of SOAPnuke v3. (a) Paired FASTQ reads undergo user-selected processing steps and read/pair filtering, yielding retained reads alongside optional singleton or merged outputs. Dashed lines mark alternative output branches: singletons form when one mate passes filters while its partner is discarded, and merging fuses compatible accepted pairs into one consensus sequence. UMI and barcode capture takes place prior to trimming, and QC accumulates metrics across the whole pipeline. Coloured segments distinguish read sequence, adapter sequence and UMI or barcode labels. (b) Input FASTQ records are batched and sent to worker threads for parsing, sequence processing, QC summarization and output preparation. Finished batches move into a queue that feeds an ordered writer, preserving the original input order of reads kept after filtering. Both actively running batches and batches waiting to be written contribute toward the in-flight batch quota and memory buffer budget. Read segments, batch IDs and execution ordering are simplified for this schematic.

The demux subcommand assigns reads to samples by barcode. The dedup subcommand groups identical full-length sequences and retains the earliest representative. The report subcommand renders saved QC data as HTML or tables. The resources subcommand lists, shows or verifies entries in local adapter and reference catalogues.

### Parallel execution and memory usage

The scheduler distributes batches of complete FASTQ records to worker threads for parsing, sequence processing, QC summarization and output preparation (Figure 2b). Workers compress gzip output with libdeflate while other batches are being processed. An ordered writer releases finished batches strictly in input order, preserving the original sequence of retained reads. For compressed input reading, the pipeline selects between zlib and rapidgzip according to the configured input decoder.

Memory consumption is controlled by two hard constraints: a ceiling on the total number of in-flight batches, and a fixed memory budget allocated per batch. Completed batches waiting for ordered output still count against both limits. This prevents unbounded queue growth when individual batches take longer to process. Per-batch QC summaries are progressively merged into running totals, eliminating the need to pass full independent statistics structures between stages. This arrangement keeps intermediate data within fixed bounds; the pipeline therefore never requires the full input dataset to reside in RAM simultaneously. The benchmark measured end-to-end preprocessing performance and cannot isolate the individual contribution of each design choice. Implementation details and validation records are provided with the source code and Supplementary Methods.

This release targets general-purpose FASTQ preprocessing. It omits the legacy HTS, stLFR and metagenomic workflows and includes a partial small-RNA profile. Table S1 lists supported features, build validation status and the functions used in the WGS benchmark.

## Availability of source code and requirements

Project name: SOAPnuke3

Project home page: https://github.com/BGI-flexlab/SOAPnuke3

Operating system(s): Linux (x86-64 and ARM64).

Programming language: Rust, with C and C++ compression libraries.

Other requirements: Bioconda installs the runtime dependencies automatically. Building from source requires Rust and Cargo (tested with version 1.99.1), a C compiler, a C++17 compiler, CMake, Make, Python 3.10 or later, and zlib development headers.

License: GPL-3.0.

Any restrictions to use by non-academics: None beyond the license terms.

bio.tools ID: soapnuke3

## Data Availability

The HG002 input reads are available from ENA under SRR37356337 [6]. GitHub hosts the evaluated SOAPnuke 3.0.0 source snapshot and Linux x86-64 executable, along with the public benchmark methods, commands, tables and figures [8]. Additional file 1 gives the supplementary methods and Tables S1–S6. A GigaDB package containing the exact tested snapshot, run scripts, logs and other reproducibility records has been prepared locally. [GigaDB deposition and id to be added.]

## Additional files

Additional file 1. Supplementary material for SOAPnuke3. File: “SOAPnuke3_supplement.pdf” (PDF). This document contains the benchmark methods, software capabilities, Tables S1–S6 and supplementary references.

## List of abbreviations

ENA: European Nucleotide Archive
GIAB: Genome in a Bottle
QC: quality control
RSS: resident set size
SNP: single-nucleotide polymorphism
UMI: unique molecular identifier
WGS: whole-genome sequencing

## Declarations

### Ethics approval and consent to participate

This study used publicly available sequencing data from the HG002 reference sample (ENA accession SRR37356337) and Genome in a Bottle benchmark resources. HG002 is covered by the Personal Genome Project’s broad consent for public genomic data sharing. No participants were recruited and no new human samples were collected for this study.

### Consent for publication

The HG002 reference data were publicly released under the originating project’s consent arrangements. No new participant data were collected for publication in this study.

### Competing interests

The authors declare that they have no competing interests.

### Funding

This research received no specific grant from any funding agency in the public, commercial or not-for-profit sectors.

### Authors’ contributions

Y.C.: Methodology, Software, Investigation, Writing – original draft. C.G.: Methodology, Software. S.L.: Software, Project administration. Y.Z.: Conceptualization, Supervision.

## Acknowledgements

Not applicable.

## Disclosure of use of AI-assisted tools including generative AI

Codex assisted evidence organization, manuscript drafting, and figure preparation. An image-generation tool supplied the visual design reference for Figure 2, which was reconstructed as editable vector artwork from the documented software workflow. Figure 1 was plotted from recorded measurements.

## Notes

https://github.com/BGI-flexlab/SOAPnuke3

### Competing Interest Statement

The authors have declared no competing interest.

