## supplementary_material for "SOAPnuke3: fast and memory-efficient FASTQ preprocessing"

Benchmark methods · Table S1 · Table S2 · Table S3 · Table S4 · Table S5 · Table S6

#### Supplementary methods

This benchmark compares basic paired-end WGS preprocessing profiles on one HG002 dataset. Quality trimming was included for Trimmomatic and Cutadapt; adapter trimming, overlap correction, merging and read deduplication were not benchmarked. The results therefore describe the configured profiles, rather than the full optional feature set of each tool.

##### 1. Computing environment

Preprocessing measurements used a shared Linux x86-64 server with two Intel Xeon Gold 6442Y processors, 24 physical cores per socket and 96 logical CPUs in total. Input and output files resided on Lustre. Tools were tested with 8, 16 and 32 requested threads, with CPU affinity selecting distinct physical cores balanced between the sockets.

After SOAPnuke3 development was completed, the release of fastp 1.4.0 prompted an updated comparison of SOAPnuke 3.0.0 and fastp 1.4.0. These tools were measured again on the same server. Because concurrent server activity had changed, new CPU allocations were selected from the least-busy cores and then fixed across the updated measurements. Allocations A1–A3 apply to the earlier measurements of the four unchanged tools; A4–A6 apply to the updated tools. The server remained shared throughout; affinity restricted eligible CPUs but did not reserve them exclusively. The effects of changed CPU allocations and shared-server activity were not isolated, limiting comparisons across measurement periods.

| Allocation | Threads | Measurements | Eligible logical CPU IDs |
| --- | --- | --- | --- |
| A1 | 8 | Earlier tools | 0-3,24-27 |
| A2 | 16 | Earlier tools | 0-7,24-31 |
| A3 | 32 | Earlier tools | 0-15,24-39 |
| A4 | 8 | Updated tools | 2,3,4,5,27,30,31,37 |
| A5 | 16 | Updated tools | 2,3,4,5,6,7,8,9,27,30,31,37,38,41,43,44 |
| A6 | 32 | Updated tools | 2,3,4,5,6,7,8,9,10,11,13,14,15,16,17,19,26,27,29,30,31,32,34,35,36,37,38,40,41,43,44,45 |

##### 2. Input data and reference resources

The complete HG002 Illumina WGS run SRR37356337 was downloaded from the European Nucleotide Archive. Its paired gzip FASTQs contain 430,952,721 read pairs and 129,115,839,913 sequence bases, corresponding to approximately 41.6× nominal depth against the analysis reference. Read lengths range from 35 to 150 bases, with Phred+33 quality scores. The two compressed files total 58,144,003,587 bytes. All preprocessing profiles used these same files; mate-specific counts and download links are given in Table S2a.

Downstream analysis used GRCh38 without alternative loci and with hs38d1 decoys. Base-quality recalibration used the Broad 1000 Genomes high-confidence SNP and Mills/1000 Genomes indel resources. GIAB HG002 v4.2.1 variants and confident regions were reserved for evaluation. Table S2c identifies the reference files and their download locations.

##### 3. Preprocessing tools, parameters and measurements

The comparison included SOAPnuke 1.6.5, SOAPnuke 2.1.10, SOAPnuke 3.0.0, fastp 1.4.0 [1], Trimmomatic 0.41 [2] and Cutadapt 5.2 [3]. Table S2b lists the software and checksums of the measured executables or launchers. Table S3 gives the executed command templates. Only executable locations, file locations and thread counts are represented by placeholders.

All profiles required a minimum retained read length of 30 bases. SOAPnuke 1.6.5 and 2.1.10 counted $Q \leq 5$ as low quality and rejected reads with low-quality fractions ≥0.5 or N fractions ≥0.05. SOAPnuke 3.0.0 used $Q < 6$, rejecting fractions strictly above 0.5 and 0.05, with both mates required to pass. Thus the low-quality base definition agrees for integer Q scores, but the rejection boundaries differ. The complete benchmark record attributes the five additional pairs retained by SOAPnuke3 to the low-quality fraction boundary. Adapter processing, overlap correction and merging were disabled in the SOAPnuke profiles.

Fastp used Q6, a 50% low-quality limit and an absolute seven-N limit; adapter trimming, poly-G trimming and duplication evaluation were disabled. Trimmomatic applied `LEADING:20`, `TRAILING:20`, `BASECOUNT:N:0:7` and `MINLEN:30` in that order. Cutadapt used cumulative-score quality trimming at both ends with Q20, a 5% N limit and rejection of the pair when either mate failed. These filtering and trimming profiles are not identical, particularly for variable-length reads.

SOAPnuke 1.6.5 used its native zlib compression default. SOAPnuke 2.1.10 used its native gzip level 2 and default batch size of 2,500 multiplied by the thread count. SOAPnuke 3.0.0, Trimmomatic and Cutadapt explicitly used gzip level 4; fastp used its native default level 4. Equal compression levels do not imply equal implementations or output sizes. Trimmomatic used Java 25.0.5+8 and Cutadapt used CPython 3.13.13.

There were three preprocessing repetitions per tool and thread setting, giving 54 observations. The updated SOAPnuke3/fastp comparison contributed 18 measurements on 4–5 November 2026; the other four tools contributed 36 previously accepted measurements. Timed executions were sequential. Output validation occurred outside the timed interval and did not run concurrently with updated-tool measurements. The first updated repetitions preceded output validation; later repetitions interleaved validation and cleanup, so filesystem cache conditions were not uniform.

Wall time includes startup, input decoding, processing, output compression and writing, and native report generation. GNU time supplied elapsed time, user/system CPU time and peak process resident set size (RSS). CPU percentage is 100 × (user + system CPU seconds) / wall seconds; 100% represents one effective core. Throughput is the combined compressed input size in decimal MB divided by elapsed seconds. RSS is converted from KiB to GiB by dividing by 1,048,576; the same process high-water metric was recorded for every tool. It does not measure simultaneous total memory across a process tree. In particular, Cutadapt’s multiprocess execution means its recorded RSS cannot establish its total-job memory use or support a ranking of total memory requirements across tools.

Table S4a reports the median and observed range of each metric across three repetitions; Table S4b gives all 54 observations. Metrics were aggregated independently using saved precision, then rounded for display. Figure 1 shows the same observations and medians. The measurements compare the documented profiles under shared-server conditions.

#### 4. Output validation and downstream inputs

Validation checked gzip/FASTQ integrity, mate synchronization, retained-pair and base counts, and agreement with native reports. Ordered decompressed hashes checked read content and order; unordered paired-content fingerprints allowed content comparisons independent of order. All 18 updated runs underwent complete output scans. For the four unchanged tools, the retained T32 outputs had full scans, while other timing repetitions used their accepted execution and report checks.

Table S5 gives retained paired reads and bases. Trimmomatic additionally produced 28,531 R1-only and 9,311 R2-only reads, which were excluded from downstream analysis. Input pairs absent from paired output = input pairs − retained pairs. For Trimmomatic, 430,952,721 − 430,889,593 = 63,128 pairs: 28,531 produced an R1-only read, 9,311 produced an R2-only read and 25,286 had both mates discarded.

The retained T32 pair from each profile supplied the downstream comparison; for the updated tools, this was the first repetition. Their cleaned FASTQs were byte-identical to the previously analyzed inputs, so the existing downstream results were retained. SOAPnuke 1.6.5 and 2.1.10 retained matching unordered paired content but different FASTQ ordering; their alignment results also differed.

#### 5. Downstream analysis and variant evaluation

The common workflow used BWA-MEM2, samtools 1.18, GATK 4.6.2.0 and bcftools 1.17, with Java 17.0.21+9 for GATK and RTG. The BWA-MEM2 executable came from the v2.3 release asset and reports version 2.2.1, consistent with the internal version string retained in the v2.3 source. Versions are summarized in Table S2b.

Reads were aligned to GRCh38/hs38d1 and coordinate-sorted. Each analysis used 16 physical cores; BWA-MEM2 requested 15 threads and samtools sort used `-@ 1`. Read groups specified HG002 and the Illumina platform. GATK MarkDuplicates marked duplicates without removing records. BaseRecalibrator and ApplyBQSR used the known sites in Table S2c; GIAB truth calls were not used for recalibration.

HaplotypeCaller used the diploid default and GVCF mode, with one native PairHMM thread per call. The reference was partitioned into 26 groups of whole contigs, covering all 2,580 contigs once, with up to 16 concurrent shard jobs. GatherVcfs combined GVCFs in reference order, followed by a single GenotypeGVCFs invocation.

SNPs were filtered when any of the following held: QD < 2, QUAL < 30, SOR > 3, FS > 60, MQ < 40, MQRankSum < −12.5 or ReadPosRankSum < −8. Indels were filtered for QD < 2, QUAL < 30, FS > 200 or ReadPosRankSum < −20. Missing annotations passed their corresponding filter expressions. Selected SNP and indel records were combined, and PASS calls were evaluated; other query variant types were excluded.

Hap.py 0.3.15 with RTG vcfeval 3.13 compared calls with GIAB HG002 GRCh38 v4.2.1 in the same autosomal confident regions for every profile. The BED contains 481,622 intervals covering 2,542,242,843 bases on chromosomes 1–22. Evaluation was genotype-aware and haplotype-based, following established small-variant benchmarking principles [4].

Table S6 reports accuracy and the underlying counts. Precision is Query TP / (Query TP + Query FP), recall is Truth TP / (Truth TP + Truth FN), and F1 is their harmonic mean. Query and truth TP counts can differ because of variant representation. Query UNK counts are listed separately and do not enter the precision denominator. Truth totals are 3,365,127 SNPs and 525,469 indels.

Each profile is associated with one downstream analysis. The small accuracy differences do not establish filtering superiority: preprocessing semantics and FASTQ ordering differ, and the contribution of read order has not been isolated. The benchmark evaluates ordinary paired-end WGS preprocessing; separate software qualification is summarized with Table S1.

### Table S1. SOAPnuke3 functions and benchmark scope

| Function | Capabilities and important defaults | Used in WGS benchmark |
| --- | --- | --- |
| FASTQ input | Single-end, separate-mate and interleaved reads; ordered lane inputs. | Paired, separate-mate input |
| Compression | zlib/rapidgzip input; libdeflate gzip output; default output level 4. | Gzip input/output |
| Read filtering | Length, quality, N-content and complexity filters; minimum-length default 1; default pair policy both-pass. | Quality/N/length filters |
| Trimming | Fixed cuts, quality and terminal-homopolymer trimming; supplied or inferred adapters with substitution-based matching. | Not enabled |
| Overlap correction and merging | Optional correction or merged-read output for paired reads; both-pass required; off by default. | Not enabled |
| UMI/barcode and region handling | The process command captures labels and retains selected regions using original read positions. Sample assignment uses demux. | Not enabled |
| Reference screening | Exact k-mer matching with inspect, retain or remove actions; not general alignment. | Not enabled |
| Small-RNA profile | Specialized single-end profile; not a complete historical filtersRNA implementation. | Not used |
| Output management | Sampling, synchronized splitting and optional singleton/rejected/transformed outputs. | Paired output only |
| Quality control and reports | JSON and optional HTML; input/accepted/written populations and optional prefix-repetition summaries; no duplicate removal. | JSON QC and counts |
| Parallel execution | Distributed batch work and ordered output; managed work and waiting buffers; memory controls are not an RSS ceiling. | 8/16/32-thread profiles |
| Demultiplexing (demux) | Assigns reads to samples from inline, index-read or declared tag barcodes. | Not used |
| Deduplication (dedup) | Groups reads or pairs by complete sequence and retains the earliest representative in input order. | Not used |
| Reporting (report) | Renders saved QC reports or produces supported named exports. | Not used as a separate command |
| Local resources (resources) | Lists, displays and verifies local adapter and reference catalogues. | Not used |
| Historical workflows | The filterHts, filterStLFR and filterMeta workflows are unavailable in this release. | Not applicable |

Release qualification. The tested SOAPnuke 3.0.0 build passed 318 regular native tests, a separate 120-second smoke test, 49 process CLI calls and 24 module/help calls, with focused adapter/overlap and API checks. A separate comparison used 600,000 distinct read pairs from nonrandom prefixes of three libraries, checking FASTQ bytes and QC results against a pinned reference executable. Eight resource checks covered single-end/paired-end inputs at 16 and 32 threads. Named-export tests covered pinned MultiQC and RawR consumers. These tests qualify software behavior within their stated scope; the complete HG002 experiment exercises the functions indicated above.

Implementation. Record-aligned batches distribute parsing, processing, QC and libdeflate output preparation across workers. Reservations account for active batches and completed batches waiting for ordered output. Batch-local QC summaries merge into cumulative statistics. The WGS automatic decoder selected rapidgzip with one decoder thread per mate. Individual architectural contributions were not isolated experimentally.

### Table S2. Input data, software and reference resources

#### S2a. Input FASTQs

| Mate | Reads | Sequence bases | Compressed bytes | MD5 |
| --- | --- | --- | --- | --- |
| R1 | 430,952,721 | 64,557,509,555 | 29,347,902,375 | 7a7a0342024b63a37126e13b65102d51 |
| R2 | 430,952,721 | 64,558,330,358 | 28,796,101,212 | 4d59c35c646a95166930d6ea9a3785e9 |

HG002, ENA SRR37356337. Downloads: R1, R2.

#### S2b. Software used in the comparison

| Preprocessing tool | Artifact | SHA-256 of tested artifact |
| --- | --- | --- |
| SOAPnuke 1.6.5 | Executable | fe168bf93d4d9ccf3d7c3067c6bb8187e22fe33c6d88373ed55600da095a40c2 |
| SOAPnuke 2.1.10 | Executable | d47c1994a6f45790075d565e5bb0b300e0e5652aa421faad58972be8f4b2ea13 |
| SOAPnuke 3.0.0 | Executable | 17f371826e6b7435a8c017bc95f7762838486f21892e0303451e4b606e0831c8 |
| fastp 1.4.0 | Executable | e56c3218b76cc1d6d8a7a32315fa6a41407f5d271fe561fc62cee15941190844 |
| Trimmomatic 0.41 | JAR | 63382643321833f844ebe6099cfd95d9cb653832d9624d793b8643d6bb56793f |
| Cutadapt 5.2 | Launcher | 440796f3ad789694b91c334d15648614ab9043fdf797433676b2d1c554d3b961 |

The original papers for fastp [1], Trimmomatic [2] and Cutadapt [3] describe the respective tools. Trimmomatic used Java 25.0.5+8; Cutadapt used CPython 3.13.13. Checksums identify the artifacts used for these measurements; complete original build records and environment locks remain in the reproducibility archive.

| Analysis step | Software | Version |
| --- | --- | --- |
| Alignment | BWA-MEM2 | v2.3 release asset; executable reports 2.2.1 |
| Alignment processing | samtools | 1.18; HTSlib 1.17 |
| Variant calling | GATK | 4.6.2.0 |
| VCF processing | bcftools | 1.17; HTSlib 1.17 |
| Variant evaluation | hap.py / RTG vcfeval | 0.3.15 / 3.13 |
| GATK/RTG runtime | Java | 17.0.21+9 |

The BWA-MEM2 v2.3 upstream source retains the internal version string 2.2.1; the release label and reported executable version therefore differ.

##### S2c. Reference and evaluation resources

| Purpose | Resource | Source |
| --- | --- | --- |
| Alignment reference | GRCh38 no-alt + hs38d1; GCA_000001405.15 | Download |
| BQSR SNP sites | 1000 Genomes phase 1 high-confidence SNPs, hg38/v0 | Download |
| BQSR indel sites | Mills and 1000 Genomes gold-standard indels, hg38/v0 | Download |
| GIAB truth variants | HG002 GRCh38 v4.2.1, chromosomes 1–22 | Download |
| Evaluation regions | HG002 v4.2.1 benchmark_noinconsistent BED | Download |

Reference and truth files, together with their indexes and checksums, are preserved in the reproducibility record. The evaluation BED covers 2,542,242,843 bases in 481,622 autosomal intervals.

#### Table S3. Executed preprocessing commands

| Tool | Command template |
| --- | --- |
| SOAPnuke 1.6.5 | `TOOL filter -1 INPUT_R1 -2 INPUT_R2 -C clean.R1.fastq.gz -D clean.R2.fastq.gz -o OUT -T THREADS -l 5 -q 0.5 -n 0.05 --minLen 30 -Q 2 -G` |
| SOAPnuke 2.1.10 | `TOOL filter -1 INPUT_R1 -2 INPUT_R2 -C clean.R1.fastq.gz -D clean.R2.fastq.gz -o OUT -T THREADS -l 5 -q 0.5 -n 0.05 -4 30 -c PHRED33_CONFIG` |
| SOAPnuke 3.0.0 | `TOOL process --r1 INPUT_R1 --r2 INPUT_R2 --out1 OUT/clean.R1.fastq.gz --out2 OUT/clean.R2.fastq.gz --report OUT/qc.json --input-phred 33 --output-phred 33 --threads THREADS --decoder auto --low-q 6 --max-low-q-fraction 0.5 --max-n-fraction 0.05 --min-length 30 --pair-policy both-pass --gzip-level 4` |
| fastp 1.4.0 | `TOOL -i INPUT_R1 -I INPUT_R2 -o OUT/clean.R1.fastq.gz -O OUT/clean.R2.fastq.gz -w THREADS -A -G --dont_eval_duplication -q 6 -u 50 -n 7 -l 30 -j OUT/fastp.json -h OUT/fastp.html` |
| Trimmomatic 0.41 | `TOOL PE -threads THREADS -phred33 -validatePairs -compressLevel 4 -summary OUT/summary.txt INPUT_R1 INPUT_R2 OUT/clean.R1.fastq.gz OUT/singleton.R1.fastq.gz OUT/clean.R2.fastq.gz OUT/singleton.R2.fastq.gz LEADING:20 TRAILING:20 BASECOUNT:N:0:7 MINLEN:30` |
| Cutadapt 5.2 | `TOOL -j THREADS --quality-base 33 -q 20,20 --max-n 0.05 --minimum-length 30 --pair-filter any --compression-level 4 --json OUT/qc.json -o OUT/clean.R1.fastq.gz -p OUT/clean.R2.fastq.gz INPUT_R1 INPUT_R2` |

THREADS = 8, 16 or 32. TOOL is the corresponding executable or launcher; INPUT_R1/INPUT_R2 are the shared inputs; OUT is a separate output directory. PHRED33_CONFIG contains qualSys=2 and outQualSys=2. Commands retain the executed settings. Filtering semantics, compression and included reporting are described in Methods, Section 3.

### Table S4. Preprocessing performance

#### S4a. Three-run medians and observed ranges

| Tool | Threads | Wall time (s) | CPU (%) | Peak process RSS (GiB) | Input throughput (MB/s) |
| --- | ---: | ---: | ---: | ---: | ---: |
| SOAPnuke 1.6.5 | 8 | 11838.00<br>[11819.00–11860.00] | 201.0<br>[200.8–201.1] | 0.624<br>[0.624–0.624] | 4.91<br>[4.90–4.92] |
| SOAPnuke 1.6.5 | 16 | 11831.00<br>[11794.00–11838.00] | 206.1<br>[205.2–218.5] | 0.632<br>[0.632–0.632] | 4.91<br>[4.91–4.93] |
| SOAPnuke 1.6.5 | 32 | 11833.00<br>[11826.00–11851.00] | 234.1<br>[231.3–261.1] | 0.647<br>[0.647–0.647] | 4.91<br>[4.91–4.92] |
| SOAPnuke 2.1.10 | 8 | 2022.21<br>[2013.67–2036.87] | 770.3<br>[765.3–771.6] | 0.988<br>[0.984–0.993] | 28.75<br>[28.55–28.87] |
| SOAPnuke 2.1.10 | 16 | 1477.57<br>[1474.86–1558.49] | 1549.1<br>[1493.8–1551.1] | 2.735<br>[2.720–2.757] | 39.35<br>[37.31–39.42] |
| SOAPnuke 2.1.10 | 32 | 1201.45<br>[1183.10–1207.62] | 3135.4<br>[3118.3–3175.0] | 8.530<br>[8.488–8.563] | 48.39<br>[48.15–49.15] |
| SOAPnuke 3.0.0 | 8 | 680.48<br>[637.58–996.13] | 618.9<br>[597.3–652.1] | 0.084<br>[0.082–0.086] | 85.45<br>[58.37–91.19] |
| SOAPnuke 3.0.0 | 16 | 376.90<br>[373.99–393.37] | 1060.5<br>[1028.9–1067.3] | 0.130<br>[0.129–0.142] | 154.27<br>[147.81–155.47] |
| SOAPnuke 3.0.0 | 32 | 376.49<br>[375.52–379.72] | 1223.0<br>[1198.2–1228.3] | 0.225<br>[0.225–0.226] | 154.44<br>[153.12–154.84] |
| fastp 1.4.0 | 8 | 876.52<br>[866.23–905.19] | 565.6<br>[565.5–566.9] | 0.176<br>[0.175–0.176] | 66.34<br>[64.23–67.12] |
| fastp 1.4.0 | 16 | 614.65<br>[612.52–639.30] | 825.7<br>[803.5–827.2] | 0.280<br>[0.280–0.281] | 94.60<br>[90.95–94.93] |
| fastp 1.4.0 | 32 | 507.37<br>[505.03–507.68] | 1157.6<br>[1157.3–1166.8] | 0.533<br>[0.528–0.534] | 114.60<br>[114.53–115.13] |
| Trimmomatic 0.41 | 8 | 15528.00<br>[15126.00–19566.00] | 154.9<br>[143.8–157.9] | 4.067<br>[3.950–5.325] | 3.74<br>[2.97–3.84] |
| Trimmomatic 0.41 | 16 | 15666.00<br>[15481.00–15780.00] | 159.0<br>[156.5–160.4] | 5.938<br>[5.898–8.304] | 3.71<br>[3.68–3.76] |
| Trimmomatic 0.41 | 32 | 15475.00<br>[15154.00–15962.00] | 161.5<br>[159.1–162.9] | 9.749<br>[9.617–9.968] | 3.76<br>[3.64–3.84] |
| Cutadapt 5.2 | 8 | 1147.96<br>[980.97–1186.35] | 538.5<br>[510.3–578.0] | 0.123<br>[0.121–0.126] | 50.65<br>[49.01–59.27] |
| Cutadapt 5.2 | 16 | 772.07<br>[749.50–918.97] | 788.2<br>[709.4–800.1] | 0.177<br>[0.169–0.182] | 75.31<br>[63.27–77.58] |
| Cutadapt 5.2 | 32 | 751.98<br>[748.40–790.94] | 806.4<br>[805.6–844.4] | 0.081<br>[0.080–0.291] | 77.32<br>[73.51–77.69] |

Values are medians [minimum–maximum], $n = 3$ per row. Metrics were summarized independently before rounding. CPU 100% represents one effective core. Throughput uses combined compressed-input decimal MB/s. Peak process RSS is not simultaneous total process-tree memory. In particular, Cutadapt’s RSS values must not be interpreted as total-job memory or evidence of the lowest memory requirement.

#### S4b. All 54 preprocessing observations

| Tool | Threads | Repeat | Wall time (s) | CPU (%) | Peak process RSS (GiB) | Input throughput (MB/s) | Allocation |
| --- | ---: | ---: | ---: | ---: | ---: | ---: | --- |
| SOAPnuke 1.6.5 | 8 | 1 | 11838.00 | 200.8 | 0.624 | 4.91 | A1 |
| SOAPnuke 1.6.5 | 8 | 2 | 11819.00 | 201.1 | 0.624 | 4.92 | A1 |
| SOAPnuke 1.6.5 | 8 | 3 | 11860.00 | 201.0 | 0.624 | 4.90 | A1 |
| SOAPnuke 1.6.5 | 16 | 1 | 11794.00 | 218.5 | 0.632 | 4.93 | A2 |
| SOAPnuke 1.6.5 | 16 | 2 | 11838.00 | 206.1 | 0.632 | 4.91 | A2 |
| SOAPnuke 1.6.5 | 16 | 3 | 11831.00 | 205.2 | 0.632 | 4.91 | A2 |
| SOAPnuke 1.6.5 | 32 | 1 | 11833.00 | 234.1 | 0.647 | 4.91 | A3 |
| SOAPnuke 1.6.5 | 32 | 2 | 11826.00 | 261.1 | 0.647 | 4.92 | A3 |
| SOAPnuke 1.6.5 | 32 | 3 | 11851.00 | 231.3 | 0.647 | 4.91 | A3 |
| SOAPnuke 2.1.10 | 8 | 1 | 2022.21 | 770.3 | 0.988 | 28.75 | A1 |
| SOAPnuke 2.1.10 | 8 | 2 | 2013.67 | 771.6 | 0.984 | 28.87 | A1 |
| SOAPnuke 2.1.10 | 8 | 3 | 2036.87 | 765.3 | 0.993 | 28.55 | A1 |
| SOAPnuke 2.1.10 | 16 | 1 | 1474.86 | 1551.1 | 2.720 | 39.42 | A2 |
| SOAPnuke 2.1.10 | 16 | 2 | 1477.57 | 1549.1 | 2.757 | 39.35 | A2 |
| SOAPnuke 2.1.10 | 16 | 3 | 1558.49 | 1493.8 | 2.735 | 37.31 | A2 |
| SOAPnuke 2.1.10 | 32 | 1 | 1207.62 | 3118.3 | 8.563 | 48.15 | A3 |
| SOAPnuke 2.1.10 | 32 | 2 | 1183.10 | 3175.0 | 8.530 | 49.15 | A3 |
| SOAPnuke 2.1.10 | 32 | 3 | 1201.45 | 3135.4 | 8.488 | 48.39 | A3 |
| SOAPnuke 3.0.0 | 8 | 1 | 680.48 | 618.9 | 0.082 | 85.45 | A4 |
| SOAPnuke 3.0.0 | 8 | 2 | 996.13 | 597.3 | 0.086 | 58.37 | A4 |
| SOAPnuke 3.0.0 | 8 | 3 | 637.58 | 652.1 | 0.084 | 91.19 | A4 |
| SOAPnuke 3.0.0 | 16 | 1 | 393.37 | 1028.9 | 0.142 | 147.81 | A5 |
| SOAPnuke 3.0.0 | 16 | 2 | 373.99 | 1067.3 | 0.129 | 155.47 | A5 |
| SOAPnuke 3.0.0 | 16 | 3 | 376.90 | 1060.5 | 0.130 | 154.27 | A5 |
| SOAPnuke 3.0.0 | 32 | 1 | 379.72 | 1198.2 | 0.225 | 153.12 | A6 |
| SOAPnuke 3.0.0 | 32 | 2 | 375.52 | 1228.3 | 0.226 | 154.84 | A6 |
| SOAPnuke 3.0.0 | 32 | 3 | 376.49 | 1223.0 | 0.225 | 154.44 | A6 |

Repeat numbers identify preprocessing repetitions, not biological replicates. CPU allocations A1–A6 are defined in Methods, Section 1. All runs are included; timing dates and cache conditions are described in Section 3. Peak process RSS is not simultaneous total process-tree memory; Cutadapt’s values do not establish total-job memory or its rank among tools.

#### S4b. All 54 preprocessing observations (continued)

| Tool | Threads | Repeat | Wall time (s) | CPU (%) | Peak process RSS (GiB) | Input throughput (MB/s) | Allocation |
| --- | ---: | ---: | ---: | ---: | ---: | ---: | --- |
| fastp 1.4.0 | 8 | 1 | 876.52 | 565.5 | 0.176 | 66.34 | A4 |
| fastp 1.4.0 | 8 | 2 | 905.19 | 566.9 | 0.175 | 64.23 | A4 |
| fastp 1.4.0 | 8 | 3 | 866.23 | 565.6 | 0.176 | 67.12 | A4 |
| fastp 1.4.0 | 16 | 1 | 639.30 | 803.5 | 0.281 | 90.95 | A5 |
| fastp 1.4.0 | 16 | 2 | 612.52 | 827.2 | 0.280 | 94.93 | A5 |
| fastp 1.4.0 | 16 | 3 | 614.65 | 825.7 | 0.280 | 94.60 | A5 |
| fastp 1.4.0 | 32 | 1 | 507.37 | 1157.6 | 0.534 | 114.60 | A6 |
| fastp 1.4.0 | 32 | 2 | 505.03 | 1166.8 | 0.528 | 115.13 | A6 |
| fastp 1.4.0 | 32 | 3 | 507.68 | 1157.3 | 0.533 | 114.53 | A6 |
| Trimmomatic 0.41 | 8 | 1 | 15126.00 | 157.9 | 5.325 | 3.84 | A1 |
| Trimmomatic 0.41 | 8 | 2 | 15528.00 | 154.9 | 4.067 | 3.74 | A1 |
| Trimmomatic 0.41 | 8 | 3 | 19566.00 | 143.8 | 3.950 | 2.97 | A1 |
| Trimmomatic 0.41 | 16 | 1 | 15481.00 | 160.4 | 8.304 | 3.76 | A2 |
| Trimmomatic 0.41 | 16 | 2 | 15780.00 | 159.0 | 5.938 | 3.68 | A2 |
| Trimmomatic 0.41 | 16 | 3 | 15666.00 | 156.5 | 5.898 | 3.71 | A2 |
| Trimmomatic 0.41 | 32 | 1 | 15154.00 | 161.5 | 9.617 | 3.84 | A3 |
| Trimmomatic 0.41 | 32 | 2 | 15962.00 | 159.1 | 9.968 | 3.64 | A3 |
| Trimmomatic 0.41 | 32 | 3 | 15475.00 | 162.9 | 9.749 | 3.76 | A3 |
| Cutadapt 5.2 | 8 | 1 | 980.97 | 578.0 | 0.126 | 59.27 | A1 |
| Cutadapt 5.2 | 8 | 2 | 1186.35 | 510.3 | 0.123 | 49.01 | A1 |
| Cutadapt 5.2 | 8 | 3 | 1147.96 | 538.5 | 0.121 | 50.65 | A1 |
| Cutadapt 5.2 | 16 | 1 | 749.50 | 800.1 | 0.169 | 77.58 | A2 |
| Cutadapt 5.2 | 16 | 2 | 918.97 | 709.4 | 0.182 | 63.27 | A2 |
| Cutadapt 5.2 | 16 | 3 | 772.07 | 788.2 | 0.177 | 75.31 | A2 |
| Cutadapt 5.2 | 32 | 1 | 790.94 | 844.4 | 0.291 | 73.51 | A3 |
| Cutadapt 5.2 | 32 | 2 | 751.98 | 806.4 | 0.080 | 77.32 | A3 |
| Cutadapt 5.2 | 32 | 3 | 748.40 | 805.6 | 0.081 | 77.69 | A3 |

Repeat numbers identify preprocessing repetitions, not biological replicates. CPU allocations A1–A6 are defined in Methods, Section 1. All runs are included; timing dates and cache conditions are described in Section 3. Peak process RSS is not simultaneous total process-tree memory; Cutadapt’s values do not establish total-job memory or its rank among tools.

### Table S5. Retained reads and sequence bases

| Tool | Retained pairs | Retained bases (both mates) | Input pairs absent from paired output |
| --- | --- | --- | --- |
| SOAPnuke 1.6.5 | 430,883,993 | 129,098,050,375 | 68,728 |
| SOAPnuke 2.1.10 | 430,883,993 | 129,098,050,375 | 68,728 |
| SOAPnuke 3.0.0 | 430,883,998 | 129,098,051,345 | 68,723 |
| fastp 1.4.0 | 430,889,028 | 129,098,519,159 | 63,693 |
| Trimmomatic 0.41 | 430,889,593 | 129,041,341,654 | 63,128 |
| Cutadapt 5.2 | 429,492,691 | 128,286,263,263 | 1,460,030 |

Counts describe the paired FASTQs used for downstream comparison. Sequence bases exclude headers and quality strings. For SOAPnuke 1.6.5 and 2.1.10, base totals are from the native QC reports; the other base totals are supported by complete output scans.

| Trimmomatic singleton output | Reads | Sequence bases |
| --- | --- | --- |
| R1-only | 28,531 | 4,263,407 |
| R2-only | 9,311 | 1,383,978 |

These singleton outputs were excluded from downstream analysis. Input pairs absent from paired output = input pairs − retained pairs. For Trimmomatic, 63,128 = 28,531 R1-only + 9,311 R2-only + 25,286 pairs with both mates discarded. Each singleton represents one input pair absent from paired output. Validation procedures and reuse of identical cleaned inputs are described in Methods, Section 4.

### Table S6. Variant-call accuracy and underlying counts

#### S6a. Accuracy within GIAB confident regions

| Tool | Variant | Precision (%) | Recall (%) | F1 (%) |
| --- | --- | --- | --- | --- |
| SOAPnuke 1.6.5 | SNP | 99.6883 | 98.0510 | 98.8629 |
| SOAPnuke 1.6.5 | INDEL | 99.4559 | 99.0273 | 99.2411 |
| SOAPnuke 2.1.10 | SNP | 99.6875 | 98.0505 | 98.8622 |
| SOAPnuke 2.1.10 | INDEL | 99.4568 | 99.0277 | 99.2418 |
| SOAPnuke 3.0.0 | SNP | 99.6876 | 98.0504 | 98.8622 |
| SOAPnuke 3.0.0 | INDEL | 99.4573 | 99.0279 | 99.2422 |
| fastp 1.4.0 | SNP | 99.6880 | 98.0505 | 98.8625 |
| fastp 1.4.0 | INDEL | 99.4562 | 99.0277 | 99.2415 |
| Trimmomatic 0.41 | SNP | 99.6879 | 98.0485 | 98.8614 |
| Trimmomatic 0.41 | INDEL | 99.4559 | 99.0300 | 99.2425 |
| Cutadapt 5.2 | SNP | 99.6849 | 98.0568 | 98.8641 |
| Cutadapt 5.2 | INDEL | 99.4418 | 99.0469 | 99.2440 |

Higher values indicate greater agreement with GIAB. One downstream analysis is associated with each preprocessing profile. Results for byte-identical updated inputs were retained as described in Methods, Section 4. Small differences do not establish filtering superiority.

#### S6b. Counts underlying the accuracy estimates

| Tool | Variant | Query TP | Query FP | Query UNK | Truth TP | Truth FN | Truth total |
| --- | --- | ---: | ---: | ---: | ---: | ---: | ---: |
| SOAPnuke 1.6.5 | SNP | 3,299,242 | 10,317 | 385,741 | 3,299,542 | 65,585 | 3,365,127 |
| SOAPnuke 1.6.5 | INDEL | 542,489 | 2,968 | 406,153 | 520,358 | 5,111 | 525,469 |
| SOAPnuke 2.1.10 | SNP | 3,299,224 | 10,343 | 385,676 | 3,299,524 | 65,603 | 3,365,127 |
| SOAPnuke 2.1.10 | INDEL | 542,492 | 2,963 | 406,165 | 520,360 | 5,109 | 525,469 |
| SOAPnuke 3.0.0 | SNP | 3,299,220 | 10,340 | 385,651 | 3,299,520 | 65,607 | 3,365,127 |
| SOAPnuke 3.0.0 | INDEL | 542,493 | 2,960 | 406,148 | 520,361 | 5,108 | 525,469 |
| fastp 1.4.0 | SNP | 3,299,225 | 10,327 | 385,695 | 3,299,525 | 65,602 | 3,365,127 |
| fastp 1.4.0 | INDEL | 542,492 | 2,966 | 406,153 | 520,360 | 5,109 | 525,469 |
| Trimmomatic 0.41 | SNP | 3,299,156 | 10,330 | 385,891 | 3,299,456 | 65,671 | 3,365,127 |
| Trimmomatic 0.41 | INDEL | 542,503 | 2,968 | 406,531 | 520,372 | 5,097 | 525,469 |
| Cutadapt 5.2 | SNP | 3,299,435 | 10,431 | 386,909 | 3,299,735 | 65,392 | 3,365,127 |
| Cutadapt 5.2 | INDEL | 542,635 | 3,046 | 412,367 | 520,461 | 5,008 | 525,469 |

Precision uses query TP and FP; recall uses truth TP and FN. Query and truth TP counts can differ under haplotype evaluation. UNK is reported separately and is not added to FP. Integer counts retain their exact values; percentage display is rounded after calculation.

### Evidence availability

The complete record compiled on 5 November 2026 preserves the full-precision measurements, executable identities, commands, downstream scripts, environment locks and output-validation records. Public input and reference links are listed in Table S2. The software and compact benchmark record are public on GitHub (see manuscript references 6 and 8). The supporting evidence package has been prepared for GigaDB deposition. [GigaDB identifier pending.]
